# Angiogenic embryonic endothelial progenitor cell exosomes improve blood perfusion in hindlimb ischemia model

**DOI:** 10.64898/2026.12.10.772942

**Authors:** Ande X. Marini, Renato Reyes, Sree Aravindan, Dana Larocca, Jieun Lee, Ngan F. Huang

## Abstract

Peripheral artery disease affects 12 million people globally and can lead to chronic limb-threatening ischemia and amputation. Loss of blood flow due to narrowing of the vessels in extremities warrants a treatment that can promote angiogenesis and restore blood perfusion. Recent studies have utilized embryonic endothelial progenitor cell exosomes (eEPC-exosomes) for other angiogenic applications and are the focus on this study. In our study, we characterized eEPC-exosomes for typical extracellular vesicle markers and measured their diameters and concentrations. The eEPC-exosomes were analyzed for miRNAs, specifically those related to angiogenesis. Following miRNA analysis, eEPC-exosomes were applied to human umbilical cord vein endothelial cells (HUVECs) to see their effects on angiogenesis and were injected in a mouse hindlimb ischemia model to measure reperfusion following treatment. Characterization of eEPC-exosomes showed the presence of typical EV markers and diameters within the range of exosomes, at 93 ± 17.1 nm; miRNA analysis also showed an abundance of angiogenic miRNAs such as miR-126-3p, miR-126-5p, miR-130a-3p, and 130b-3p. Following treatment with eEPC-exosomes, HUVECs showed longer tube lengths and more branch points compared to HUVECs only controls. In vivo administration showed high dosage of eEPC-exosomes had increased reperfusion compared to controls. These results demonstrate the angiogenic nature of our eEPC-exosomes from miRNAs, to in vitro angiogenesis, and in vivo reperfusion.

## 1 Introduction

Cardiovascular disease is the number one cause of death globally [1], with peripheral artery disease (PAD) affecting over 230 million individuals worldwide [2]. PAD is typically associated with arterial blockages in the lower limbs and manifest with atherosclerosis and thrombosis [2]. These blockages lead to restrictive blood flow, causing difficulty in walking and discomfort. Too much restrictive blood potentially leads to chronic limb-threatening ischemia and eventual limb amputation.

Several clinical trials have tested cells as a potential therapy [3], ranging from allogeneic bone marrow cells [4; 5], autologous adipose stromal cells [6], autologous endothelial cells [7], autologous endothelial progenitor cells [8], and allogenic placental stromal cells[9]. While these therapies have shown some promise in restoration of limb blood perfusion, there are associated risks with using a completely cellular therapy. Autologous cells have demonstrated deficiencies in function from elderly patients and diabetic patients [10], both of which are affected by PAD. Alternatively, allogenic cells from healthy patients can avoid these potential deficiencies, but the risks associated with cell therapies in general still persist. For example, cells may engraft or undergo potential tumorigenesis following injection, leading to other unwanted side effects [11]. Another solution is using the secreted factors, specifically those of exosomes, to capture the angiogenic features of the cells without the need for the cells themselves.

Exosomes are small extracellular vesicles (EVs) originating from multivesicular bodies [12] within cells. These exosomes range from 30 to 150 nm in diameter and typically contain tetraspanins such CD9 and CD63 which play a role in their biogenesis. Exosomes and other associated EVs carry many of the same traits as their parent cells, indicating that regenerative stem cells would produce regenerative exosomes. Others have investigated stem cell derived exosomes for treatment of PAD and improved angiogenesis compared to controls [12; 13]. CD34^+^ stem cell exosomes restored limb perfusion [14] in vivo, similar to groups treated with the CD34^+^ stem cells themselves. Bone marrow derived mesenchymal stem cells derived EVs (MSC-EVs) promoted angiogenesis in vitro and improved reperfusion in vivo compared to controls [15]. Others have enriched induced pluripotent stem cell-derived EVs with miR-126, a known miRNA associated with angiogenesis [16]. Following enrichment, these EVs induced improved angiogenesis in vitro and caused better perfusion in vivo.

Adipose derived MSCs derived exosomes also showed improved angiogenesis in vitro and comparable perfusion ratio in vivo to adipose derived MSCs [17]. Additionally, endothelial progenitor cell derived exosomes (EPCs) transfected with miR-17-5p showed higher ratios of reperfusion and angiogenesis in vivo compared to controls and EPC-exosomes without transfection [18]. In our previous studies, we investigated the effects of embryonic EPCs (eEPC) exosomes on angiogenesis and in a stroke model [19], and hypothesize similar angiogenic effects in our hindlimb ischemia model.

In this study, we sought to see the angiogenic effects of eEPCs derived exosomes. The eEPC-exosomes were characterized for size and concentration, as well as typical surface markers associated with extracellular vesicles (EVs). Following EV characteristics, eEPCs-exosomes were analyzed for miRNA content, specifically looking at angiogenic miRNAs. After identification of angiogenic miRNAs, we compared HUVECs treated with eEPC-exosomes to human umbilical cord vein endothelial cell (HUVECs) alone to monitor tube length and angiogenic branch points. HUVECs treated with eEPC-exosomes had longer tubes and more branches compared to HUVECs only.

Finally, we tested our eEPC-exosomes in an in vivo model of hindlimb ischemia, in which we saw a high dose of eEPC-exosomes had improved perfusion ratios compared to saline controls. Our results demonstrate the potential for these eEPC-exosomes as a therapy for PAD.

## 2 Materials and Methods

### 2.1 Human embryonic endothelial progenitor cell (eEPC) culture and exosome harvest

As described previously [19; 20], human eEPCs were cultured on gelatin-coated plates and in endothelial growth media (EGM-MV2, C-39226, PromoCell, GmbH, Germany). Cells were passaged once confluency reached 80%, and media was changed every 2-3 days. When maintained in an undifferentiated state, eEPCs were cultured at 37°C, 10% CO2, and 5% O2 in a humidified environment with media changes every 2-3 days. Undifferentiated cells were passaged once confluency reached 80-90% using TrypLE Express media. Passages 10 to 13 were used to harvest exosomes. To prepare cells for exosome harvest, cells at 80% confluency were washed twice with PBS and changed to harvest media. Harvest media consisted of endothelial basal media (EBF) supplemented with VEGF, IGF, and FGF. Cells were cultured for 72 hours at 5% O2 and then collected for exosome isolation and purification.

### 2.2 Exosome isolation and purification

After collecting conditioned media (CM), CM was centrifuged at 300 × g for 5 minutes and then 1000 × g for 10 minutes at room temperature. Following centrifugation, CM was filtered using 0.2 μm filters to remove dead cells and debris. CM was then further purified through tangential flow filtration (TFF) using 100 kDa cutoff TFF cartridge (PALL Laboratory, New York). CM was fed at a feed flow rate of 40 mL/minute with a transmembrane pressure of <2 psi. This ultrafiltration process allowed for the CM to be concentrated 10-fold; CM was then centrifuged at 10,000 × g for 10 minutes. Additional purification was done using size exclusion chromatography (SEC) (qEV100 columns, Izon Science, Cambridge, MA). The qEV columns were rinsed with PBS and then 100 mL of TFF-concentrated exosomes were eluted with 6 fractions (F1-F6 for a total of 150 mL). These six fractions were pooled and further concentrated using ultrafilters (Amicon Ultrafilter-70 Centrifugal Filters (100 kDa MWCO, Millipore, MA); the final concentrated exosomes were aliquoted at 100 μl and stored at -80°C.

### 2.3 Tunable Resistive Pulse Sensing

To measure the concentration and size distribution of isolated exosomes, the Tunable Resistive Pulse Sensing (TRPS) qNano platform (iZON® Science, UK) was used. The qNano platform was initialized and calibrated according to manufacturer instructions. A polyurethane nanopore (NP150, Izon Science) was axially stretched to 47 mm, according to the qNano unit, and then used to measure particle concentration and size distribution. The Izon Control Suite software v3.3 (Izon Science) was used to process and analyze the collected data.

### 2.4 Angiogenesis tube formation assay

Angiogenesis tube formation was assessed using a CellPlayer Angiogenesis PrimeKit (Essen BioScience, Ann Arbor, MI, USA) following the manufacturer’s protocol. Human dermal fibroblasts (HDFs) were plated at day 0 in a 96-well plate. HDFs were incubated at room temperature for 1 hour in a tissue culture hood to allow for cell attachment. These HDFs were used as a feeder layer for HUVECs. Then, HUVECs-CytoLight Green were plated on top of the HDFs, incubated at room temperature for another hour, and then placed in the IncuCyte (Essen BioScience) for imaging. The next day, media was changed to treatment media, consisting of exosomes (4E7 particles per well) and VEGF (4 ng/mLl) in exosome-depleted EGM-MV2. Media was changed every 3 days, with fresh VEGF and exosomes added at each media change. Images were captured in both phase and fluorescence every 6 hours for 9 days at 10X magnification following cell seeding. The tiled field of view mosaic imaging mode was used to capture 6 images per well, which were then merged to create a single larger image. The IncuCyte Angiogenesis Analysis Module was used to quantify tube formation.

### 2.5 Small RNA-sequencing Analysis

Total RNA from exosomes was isolated using the Norgen Total RNA Kit (Norgen Biotek, Cat. # 58000) following the manufacturer’s protocol. Lysis Buffer A and Lysis Additive B were used to lyse and denature the exosomes. RNA was precipitated and bound to the spin column followed by 3 serial washes to remove contaminants. Purified RNA was then eluted in 40 μL of elution buffer and stored at -80°C until use.

Using150 ng of total RNA, small RNA libraries were prepared with the Small RNA Library Prep Kit for Illumina (Qiagen), according to the manufacturer’s protocol. Briefly, 3’ adapters were ligated to the RNA and the included column-based cleanup removed excess adapters. Following cleanup, 5’ adapters were ligated, and the input RNA was flanked by 3’ and 5’ adapters to reverse transcribe the RNA. Following reverse transcription, 14 rounds of PCR amplification was used to add unique indices. Another column-based cleanup was performed to clean up the final indexed PCR product.

The eluate was run on a 6% TBE gel for size selection. The expected library size is ∼140bp, and the corresponding band was excised from the gel and columns purified. The final libraries were quantified using a Qubit DNA High Sensitivity kit (ThermoFisher). The library size was determined using a 2100 Bioanalyzer High Sensitivity DNA Kit (Agilent Technologies, CA, USA).

Normalized libraries were pooled with 48 samples per pool, denatured, diluted to 0.8 pmol/l, and loaded onto a High Output (75 cycle) flow cell (Illumina, CA, USA), followed by sequencing (1 × 75 bp) on a NextSeq 550 (Illumina) 63. The preprocessing of raw sequencing reads involved removing adapter sequences and low-quality bases. Then edgeR within the CLC Genomics Workbench (CLCGWB) was used to perform differential gene expression analysis and then integrated into the R/Bioconductor framework. Target enrichment and functional analysis were assessed for significant differentially expressed miRNAs, using MIENTURNET 64. Briefly, comparisons with at least 10 differentially expressed miRNAs were analyzed referencing the miRTarBase database of miRNA interactions. Significant interactions were defined as having an FDR adjusted p-value < 0.05 and 2 minimum interactions. The targets of the top 10 significantly enriched miRNAs were assessed for their participation in cellular processes and functions using the Database for Annotation, Visualization, and Integrated Discovery (DAVID).

### 2.6 Mouse Hindlimb Ischemia Model

All animal studies were approved by the Institutional Animal Care and Use Committee at the Veterans Affairs Palo Alto Health Care System. Hindlimb ischemia was created using established protocols [1]. NOD.Cg-*Prkdc*^*scid*^ *Il2rg*^*tm1Wjl*^/SzJ mice (male, 8-10 weeks old, 24-26 g, Jackson Laboratory, Augusta, ME ) were anaesthetized by isoflurane. To establish hindlimb ischemia, ligation and excision of the common femoral artery from the inguinal ligament to the popliteal artery was performed. Mice were injected into the gastrocnemius muscle with either saline, high dosage eEPC-exosomes (1×10^10^ exosomes), low dosage eEPC-exosomes (1×10^9^ exosomes), or heat inactivated exosomes (1×10^9^ exosomes). On day 14 after induction of limb ischemia, the mice were humanely euthanized.

### 2.7 Laser Doppler Spectroscopy

Blood perfusion recovery of the hindlimbs was measured by laser Doppler spectroscopy at days 0, 3, 7, 10, and 14 after induction of ischemia. Mice were warmed with heated plate until a core body temperature of 37°C was measured with a rectal probe. Mice were then placed in a supine position for laser Doppler reading of the hind limbs. Blood perfusion was expressed as the mean perfusion ratio (perfusion of ischemic foot)/(perfusion of contralateral unoperated foot).

### 2.8 Statistical Analysis

Statistical analysis was performed with Prism 10 software (Graphpad, La Jolla, CA). Two-way analysis of variance (ANOVA) was used to compared HUVECs with and without eEPC-exosome treatment in terms of tube length and branch points, with Šídák’s multiple comparisons test to compare treatment groups between each day. Area under the curve analysis was compared between HUVECs treated with and without eEPC-exosomes using an unpaired t-test. One-way ANOVA was used to compare treatment groups of saline, high dosage eEPC-exosomes, low dosage eEPC-exosomes, and heat inactivated eEPC-exosomes in the hindlimb ischemia model.

## 3 Results

### 3.1 Characterization of eEPC-Exosome Cargo

We first performed an immunoblot assay to characterize the surface marker expression of the eEPC-exosomes. Typical exosome markers including FLOT-1, ICAM, ALIX, CD31, CD63, EpCAM, ANXA5, and TSG101 were detected in eEPC-exosomes (**Figure 1A**). Tunable resistive pulse sensing (TRPS) for particle sizes demonstrated that the eEPC-exosomes are 93 ± 17.1 nm in size, which is consistent with the size of exosomes (**Figure 1B**). The concentration of these exosomes was measured to be 1.18×10^12^ particles/mL. Additional characterization of these exosomes has been performed previously [19; 20].

**Figure 1:**
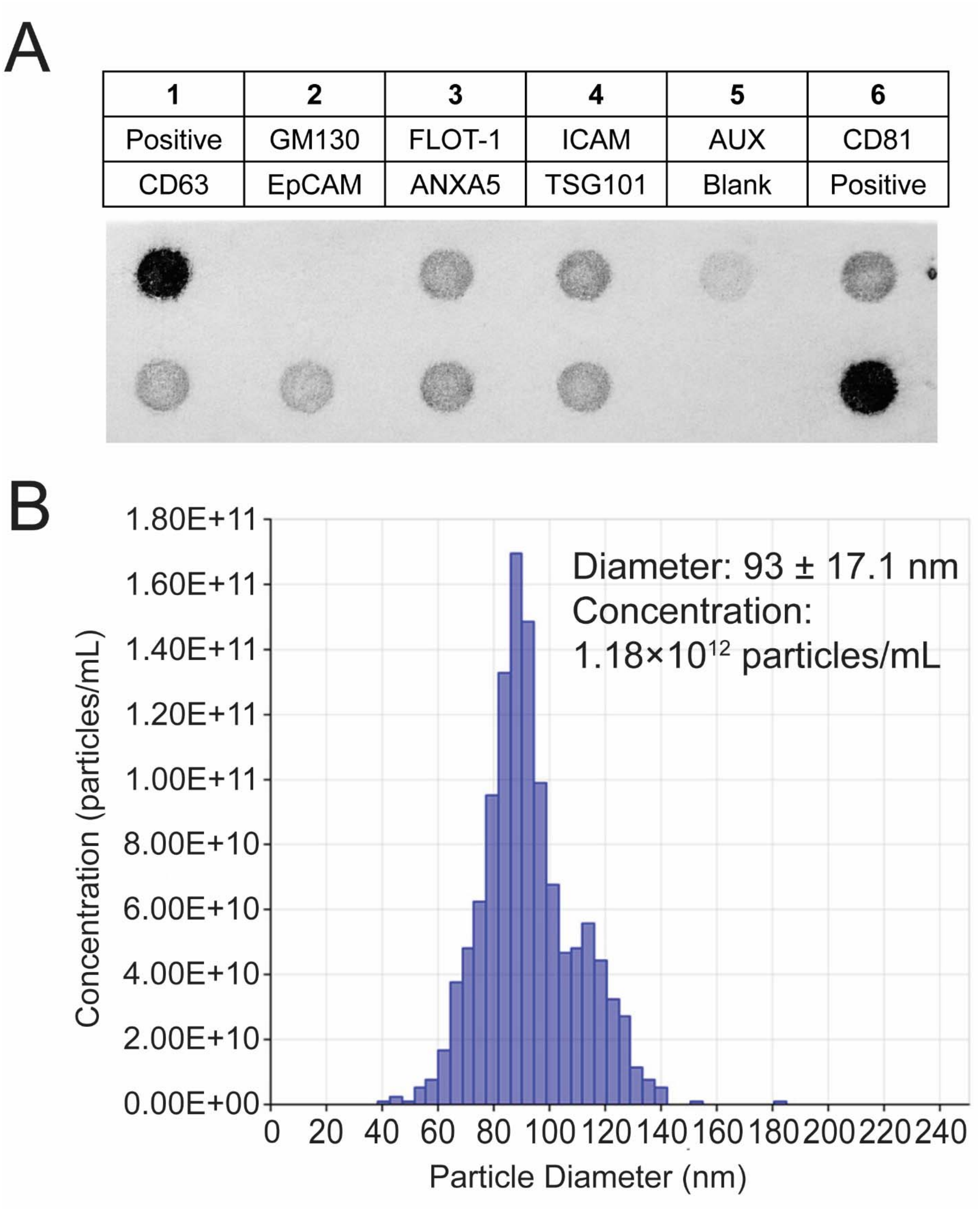
eEPC-exosomes express EV associated markers and have expected diameters. Immunoblot analysis demonstrated surface EV markers including FLOT-1, ICAM, AUX, CD81, CD63, EpCAM, ANXA5, and TSG101 (**A**). eEPC-exosomes have an average diameter of 93±17.1 nm and a concentration of 1.18×10^12^ particles/mL according to tunable resistive pulse sensing analysis (**B**).

Next, a miRNA array analysis was performed to identify miRNA content within eEPC-exosomes. There were 33 different miRNAs detected in eEPC-exosomes, with many of them having higher rates of expression compared to fibroblast derived exosomes (**Figure 2A**). The detected miRNAs could be separated into categories of pro-angiogenic (miR-126-3p, miR-130a-3p, miR-126-5p, miR-130b-3p, and miR-93-5p), miR-17∼92 family (miR-20a-5p, miR-20b-5p, miR-17-5p, miR-106a-5p, and miR-92a-3p), angiogenic restraint (miR-16-5p, miR-22-3p, miR-221-3p, miR-320a, miR-320b, miR-320c, miR-24-3p, and miR-91-5p), mTOR/IGF1R (miR-100-5p, miR-99a-5p, and miR-99b-5p), fibrosis/ECM (miR-21-5p, miR-29a-3p, and miR-199a-5p), inflammation (miR-146a-5p), metabolism/adipogenesis (let-7id-5p, let-7a-5p, let-7g-5p, miR-103a-3p, let-7b-5p, let-7c-5p, and miR-107), and EV biomarker (miR-3610). Of the 33 miRNAs, 32 out 33 had higher log fold change compared to fibroblast-derived exosomes, which serve as a reference exosome source from a non-angiogenic cell type. The most abundant miRNAs consisted of miR-126-3p, miR-126-5p, miR-130b-3p, and miR-146a-5p, which are associated with angiogenesis (miR-126-3p, miR-126-5p, miR-130b-3p) and inflammation (miR-146a-5p). Specifically, miR-126-5p and miR-126-3p are upregulated in highly vascularized tissue as well as expression in a variety of vascular endothelial cell sources [21; 22]. Additionally, miR-126-3p has shown suppression of vascular cell adhesion molecule 1 [23] while miR-126-5p promotes endothelial repair [24]. Others have shown that plasma from patients with peripheral artery disease (PAD) had decreased expression of miR-130b-3p [25]. This same study locally injected miR-130b-3p into an in vivo mouse model of PAD and saw improved blood flow [25] and treated ECs with mIR-130b-3p and saw improved angiogenesis. Yan et al. [26] have also reported miR-130b-3p in exosomes isolated from cancer cells. Heuslein et al. [27] showed that inhibition of miR-146a-5p decreased angiogenesis in vitro but increased collateral artery growth in an in vivo mouse model of femoral arterial ligation. Related to inflammation, miR-146a-5p expression increased in macrophages and monocytes when exposed to apoE and also inhibited macrophage-induced inflammation [28]. Taganov et al [29] also showed miR-146 was NF-κB dependent. Finally, miR-3610 was higher in fibroblast-derived exosomes compared to eEPC-exosomes; it is mainly an exosomal marker. Specific log fold change values and miRNAs detected can be found in **Table S1**. Various reported functions of the eEPC-exosomes were further linked to other functions (**Figure 2B**). For example, pro-angiogenic miR-126-3p has also shown lymphatic, EPC-EV cargo, and anti-inflammatory function while anti-angiogenic miR-16-5p has also shown cell cycle/survival function.

**Figure 2.**
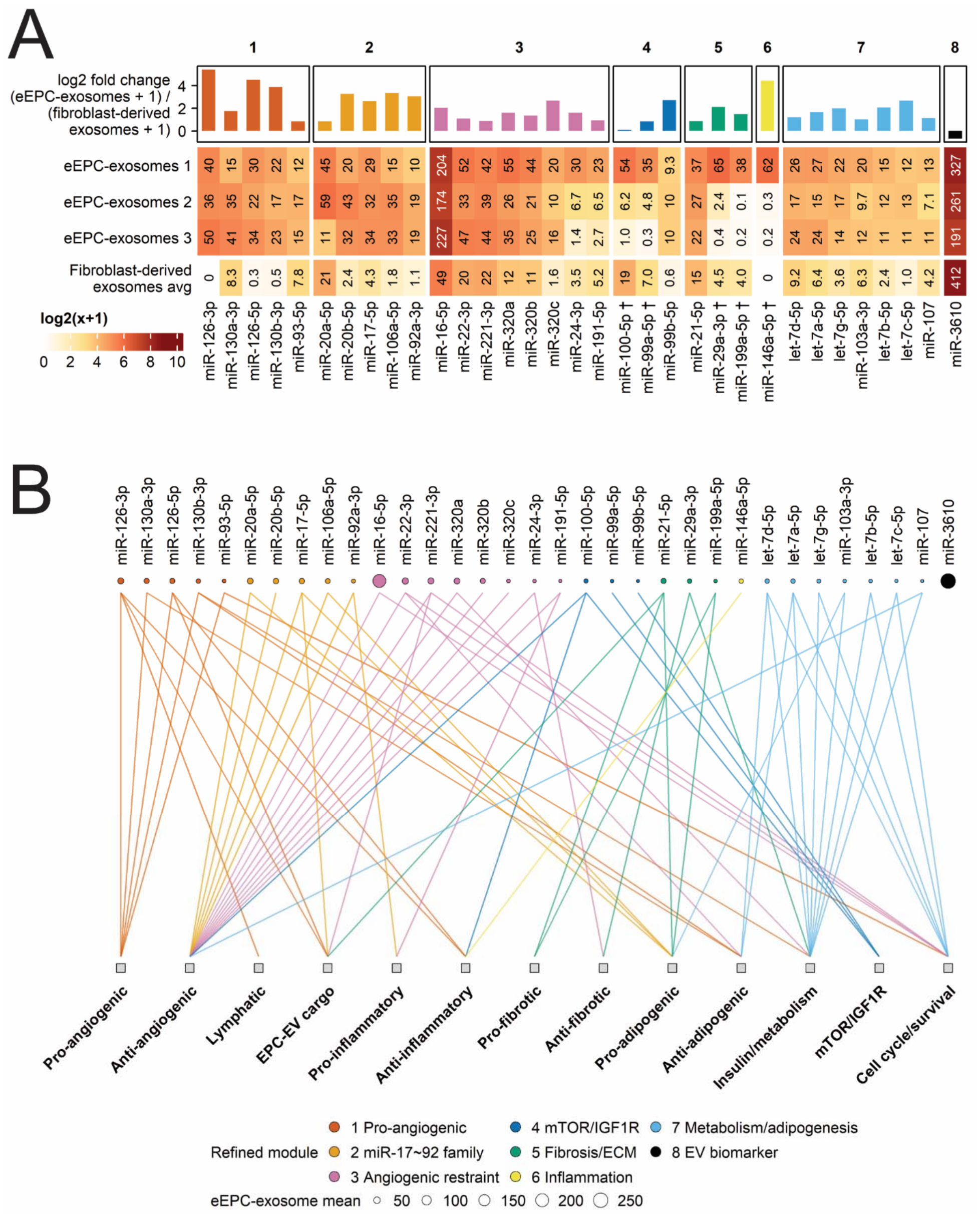
MiRNA analysis showed increased angiogenic miRNA expression in eEPC-exosomes compared to fibroblast derived exosomes. Comparison of miRNA expression between eEPC-exosomes and fibroblast derived exosomes showed higher log fold change of all miRNAs analyzed except for miR-3610, which was higher in fibroblast derived exosomes (**A**). The refined module categorized miRNAs into 8 categories: pro-angiogenic, miR-17∼92 family, angiogenic restraint, mTOR/IGF1R, fibrosis/ECM, inflammation, metabolism/adipogenesis, and EV biomarker. Various miRNAs had multiple functions aside from their primary function (**B**).

### 3.2 eEPC-Exosome Induced Angiogenesis

Having established that eEPC-exosomes may have enriched pro-angiogenic miRNAs, we next determined if these exosomes could promote angiogenesis in an in vitro tube-like formation assay. Representative images of HUVECs treated without (**Figure 3A**) and with supplementation of eEPC-exosomes (**Figure 3B**) showed branching and tube formation. HUVECs treated with eEPC-exosomes had higher number of branch points starting on day 4 and continued to have a higher number of branch points (**Figure 3C**, P<0.0001).The area under the curve (AUC) was calculated for the number of branch points across 9 days. HUVECs treated with eEPC-exosomes had higher number of points compared to untreated HUVECs (15894 ± 137 branch point AUC vs. 18635 ± 187 branch point AUC, p<0.0001, mean ± SEM) (**Figure 3E**). Similarly, the tube length was higher in HUVECs treated with eEPC-exosomes starting around day 3 (**Figure 3D**, P<0.0001). Tube length AUC was calculated for the total tube length across 9 days, and HUVECs treated with eEPC-exosomes also had longer tube lengths compared to untreated HUVECs (160971 ± 1223 tube length AUC vs. 198091 ± 1806 tube length AUC, P < 0.0001) (**Figure 3F**). These results suggest that eEPC-exosomes exert a pro-angiogenic effect.

**Figure 3.**
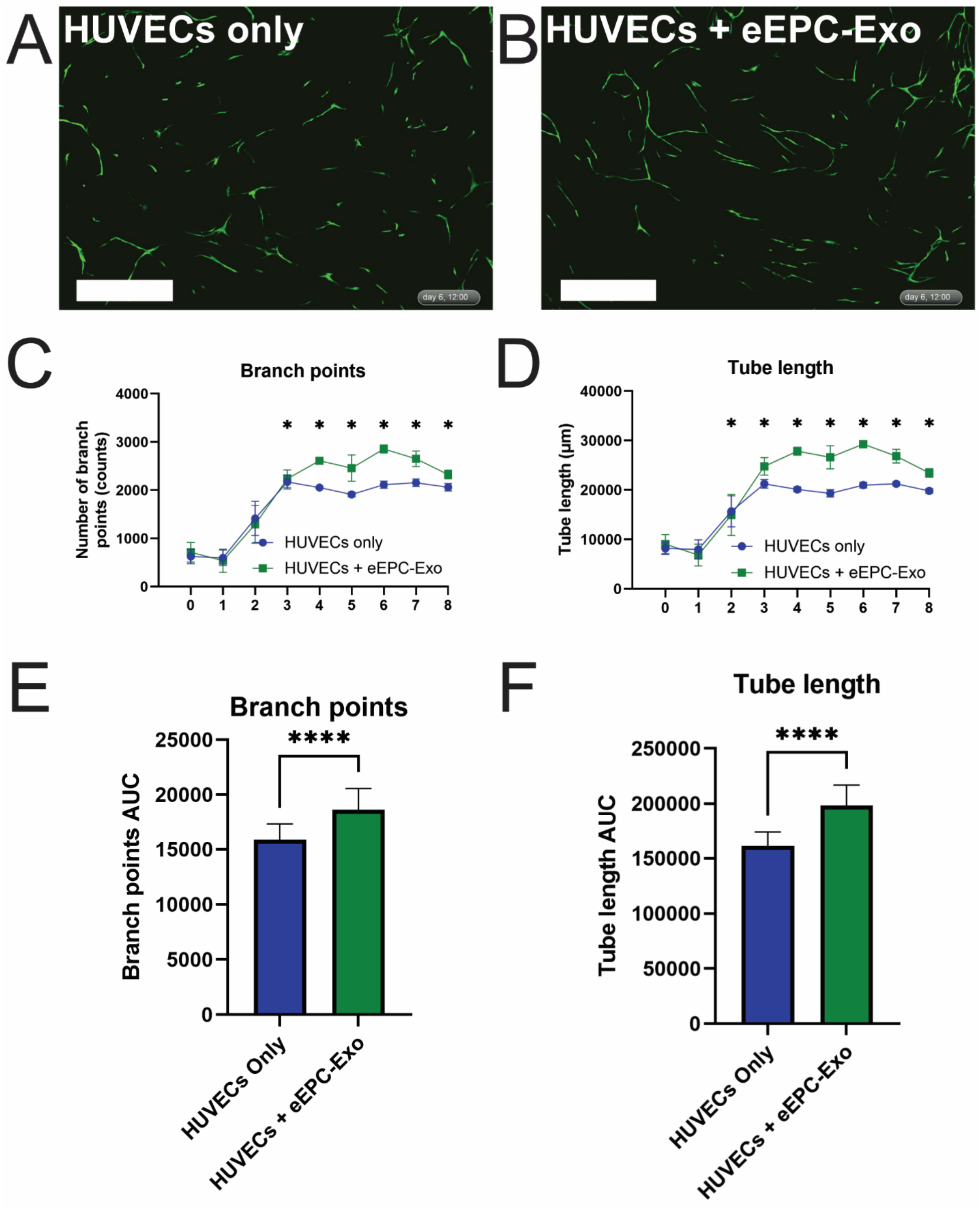
Treatment of HUVECs with eEPC-exosomes increased angiogenesis in vitro. Representative images of HUVECs with (**A**) and without (**B**) eEPC-exosomes. HUVECs treated with eEPC-exosomes had more branch points starting at day 4 (**C**) and overall according to the area under the curve (**E**), n = 10-11 images. HUVECs treated with eEPC-exosomes had longer tube lengths starting at day 3 (**D**) and overall according to the area under the curve (**F**), n = 10-11. * = p<0.05, **** = p<0.0001

To test the therapeutic efficacy of eEPC-exosomes in inducing angiogenesis in a preclinical model of PAD, we injected exosomes into mice with induced unilateral hindlimb ischemia. Exosomes comprising a higher or lower dose was injected intramuscularly into the ischemic limb on day 0, and then again on day 1 to promote an angiogenic response at early stages after limb ischemia. Reference groups consisted of heat-inactivated exosome injection or saline treatment only. Laser doppler spectroscopy measured the mean perfusion recovery in the ischemic limb and unoperated limb (**Figure 4A-D**). Compared to all groups, the eEPC-exosome treated group showed significantly higher mean perfusion ratio in the high dosage eEPC-exosome treated group (Exo-High:0.47 ± 0.12 vs. Saline: 0.26 ± 0.09, P<0.01, mean ± SD) compared to all other groups (**Figure 4E**, Exo-Low: 0.27 ± 0.15 and Exo-HI: 0.16 ± 0.07, P<0.05 compared to Exo-High), reaching nearly twice the degree of perfusion improvement compared to saline vehicle control group. Together, these findings demonstrate that eEPC-exosomes have enriched pro-therapeutic cargo and induces angiogenesis in vitro while also promoting perfusion recovery in an ischemic hindlimb model,

**Figure 4.**
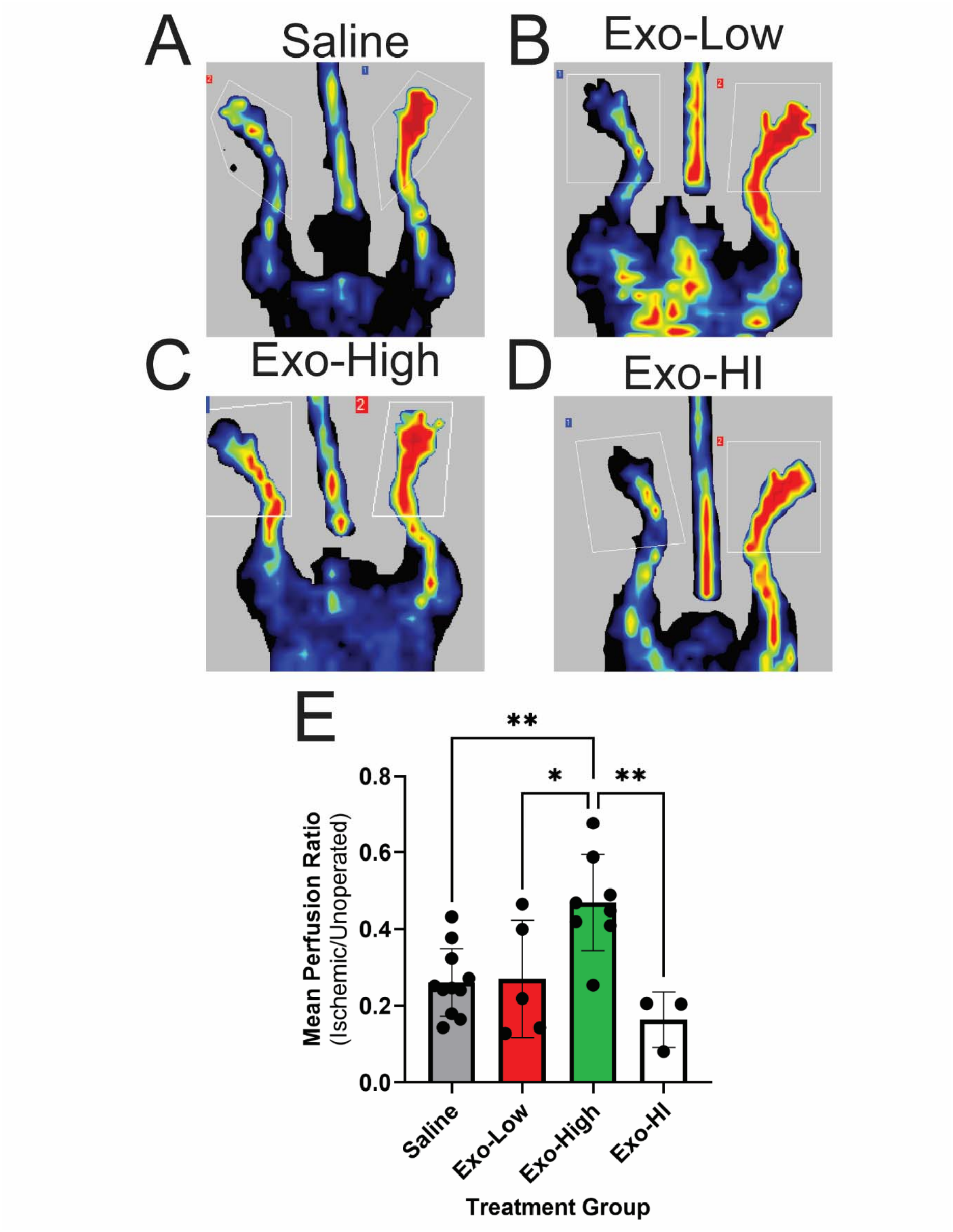
Treatment of a hindlimb ischemia mouse model with a high dosage of eEPC-exosomes had higher mean perfusion ratios compared to controls. Representative images of laser doppler measurements of saline control group (n = 11) (**A**), low dosage eEPC-exosomes (n = 5) (**B**), high dosage eEPC-exosomes (n = 8) (**C**), and heat inactivated eEPC-exosomes (n = 3) (**D**). Mean perfusion ratio measured between the ischemic and unoperated limb showed that a high dosage of eEPC-exosomes improved perfusion (**E**). * = p<0.05, ** = p<0.01

## 4 Discussion

Exosomes isolated from eEPCs demonstrated typical exosome markers and sizes (**Figure 1**). These eEPC-exosomes contained angiogenic miRNAs, including miR-126-3p, miR-130a-3p, miR-126-5p, miR-130b-3p, and miR-93-5p (**Figure 2**), along with a variety of other functions including anti-angiogenic, lymphatic, EPC-EV cargo, pro-inflammatory, anti-inflammatory, pro-fibrotic, anti-fibrotic, pro-adipogenic, insulin/metabolism, MTOR/IGF1R, and cell cycle/survival. Interestingly, miR-16-5p, an angiogenic restrictive miRNA, had the highest eEPC-exosome mean value, but compared to fibroblast derived exosomes, the log fold change was not as high compared to many of the pro-angiogenic miRNAs. These angiogenic miRNAs contained within eEPC-exosomes may have induced the seen angiogenic effects, specifically related to branch points and tube length in HUVECs (**Figure 3**) and ratio of perfusion in our murine hindlimb ischemia model (**Figure 4**).

In previous work, eEPC-exosomes also showed comparable angiogenesis in HUVECs to those cultured with complete media [20]. They also had higher expression of miR-126 compared to bone marrow derived mesenchymal stromal cell (MSC) derived exosomes. Additionally in a separate study, eEPC-exosomes had similar tube formation rates as VEGF treated HUVECs and faster rates for wound healing and tube formation compared to umbilical cord MSC derived exosomes [19].

Some of these miRNAs not only had pro-angiogenic effects, but they also had secondary effects, as depicted in the map in **Figure 2**. For example, miR-126-3p and miR-126-5p were characterized as pro-angiogenic, but they have also shown anti-inflammatory effects. Zernecke et al. [30] saw the presence of miR-126 in apoptotic bodies from HUVECs, which in turn regulated CXCL12 expression and subsequent reduction of plaques in vivo. Hu et al. [31] also found miR-21-5p within endothelial progenitor cell-derived exosomes and demonstrated their ability to increase proliferation, migration, and tube formation in HUVECs. Their study showed that miR-21-5p suppressed an inhibitor of angiogenesis, Thrombospondin-1 and saw increased re-endothelialization of the carotid artery in vivo in rats. These studies showed additional angiogenic effects of miRNAs found in our exosomes and also further demonstrated the presence of miR-21-5p in another batch of EPC-derived exosomes.

Others have also demonstrated angiogenesis when applying extracellular vesicles. Deregibus et al [32] applied EPC derived microvesicles to HUVECs and human microvascular endothelial cells (HMECs). They demonstrated successful uptake of the microvesicles into the HMECs while also showing increased proliferative activity following microvesicle treatment. Others have shown reperfusion in an ischemic kidney in rats following treatment with EPC derived microvesicles [33]. They found both miR-296 and miR-126 in their EPC derived microvesicles, indicating a potential mechanism for improved reperfusion. In an in vivo model of hindlimb ischemia, Ranghino et al. [34] saw increased capillary density and perfusion following treatment with EPC derived microvesicles. They also saw a larger angiogenic effect with treatment of EPC derived microvesicles compared to fibroblast microvesicles. Their results corroborate our own, demonstrating higher ratios of angiogenic miRNAs in eEPC-exosomes compared to fibroblast derived exosomes. They also saw the presence of miR-126, similar to our miRNA results; another angiogenic miRNA they saw was miR-296, which we did not see in our eEPC-exosomes. These differences could be due to the cell isolation and generation techniques as well as the EV origin. Our eEPCs were differentiated from embryonic stem cells while their EPCs were isolated from peripheral blood mononuclear cells. Additionally, exosomes are typically derived from multivesicular bodies and microvesicles are derived directly from the plasma membrane [35].

There are limitations to our current study. Only one cell batch of eEPCs was used for exosome isolation and treatment of HUVECs and hindlimb ischemia. Thus, our study cannot fully capture all batches of eEPCs and their associated exosomes, but other papers from our group have shown similar angiogenic effects across batches [20]. Our study did not address sex as a biological variable and only used young male mice. As peripheral artery disease typically affects older adults, it is warranted to see the effects of eEPCs on older mice and female mice to fully capture their angiogenic effects. A multitude of the miRNAs identified have also been implicated for other functions, including inflammation and fibrosis. Our study only looks at blood perfusion in vivo, but histological stains of the affect tissues should be performed to see the effect on capillary density.

This specific cell line of eEPCs showed secretion of angiogenic miRNAs within their exosomes, making them suitable for treatments of peripheral artery disease and other cardiovascular diseases. Rather than relying on patient derived samples, a cell line of eEPCs is more easily manufactured, scalable, and regulated [20]. These eEPCs specifically and other batches have demonstrated similar RNA transcriptome, indicating potential similar angiogenic effects. Additionally, MSC derived exosomes were shown to have less of an effect on angiogenesis compared to eEPC derived exosomes [20], indicating a better use case for eEPCs for angiogenic applications. The use of eEPC exosomes rather than the cell themselves also presents an advantage; the exosomes cannot undergo tumorigenesis nor engraft like live cells. In a study identifying senomorphic miRNAs, which suppress senescence, miR-21-5p was seen in “young” EVs and shown to suppress senescence [36].

Our eEPC-exosomes also contained miR-21-5p, indicating potential reduction of senescence in vitro and in vivo through this mechanism. Future studies using these eEPC-exosomes can identify potential mechanisms related to angiogenesis, fibrosis, and inflammation. In addition to miRNAs found in these exosomes, proteomic, lipidomic, and messenger RNA sequencing analyses can be performed. The effects of eEPC-exosomes should be performed on aged mice as well as female mice to see if the angiogenic effect is preserved across the lifespan and across sex.

## 6 Author Contributions

Conceptualization: D.L., J.L., and N.F.H.; methodology: A.X.M., J.L, and N.F.H.; software: J.L., validation: A.X.M., J.L., and N.F.H.; formal analysis: A.X.M., R.R., S.A., J.L.; and N.F.H., investigation: A.X.M., R.R., S.A., J.L., and N.F.H.; resources: N.F.H., writing-original draft preparation: A.X.M.; writing-review and editing: A.X.M., R.R., S.A., J.L., D.L., and N.F.H.; visualization: A.X.M. and J.L.; supervision: J.L. and N.F.H.; project administration: J.L. and N.F.H.; funding acquisition: J.L. and N.F.H. All authors have read and agreed to the published version of the manuscript.

## 8 Acknowledgments

During the preparation of this work, the author(s) used Anthropic Claude to refine code to create visual data maps. After using this tool or service, the author(s) reviewed and edited the content as need and take(s) full responsibility for the content of the publication. No generative AI or AI-assisted technologies were used.

## References

[1] L.P. Palaniappan, N.B. Allen, Z.I. Almarzooq, C.A.M. Anderson, P. Arora, C.L. Avery, C.M. Baker-Smith, N. Bansal, M.E. Currie, R.S. Earlie, W. Fan, J.L. Fetterman, B. Barone Gibbs, D.G. Heard, S. Hiremath, H. Hong, H.I. Hyacinth, C. Ibeh, T. Jiang, M.C. Johansen, D.S. Kazi, D. Ko, T.W. Kwan, M.H. Leppert, Y. Li, J.W. Magnani, K.A. Martin, S.S. Martin, E.D. Michos, M.E. Mussolino, O. Ogungbe, N.I. Parikh, M.V. Perez, S.M. Perman, A. Sarraju, N.S. Shah, M.V. Springer, M.-P. St-Onge, E.L. Thacker, S. Tierney, S.M. Urbut, H.G.C. Van Spall, J.H. Voeks, S.P. Whelton, S.S. Wong, J. Zhao, S.S. Khan E. on behalf of the American Heart Association Council on, C. Prevention Statistics, and C. Stroke Statistics, 2026 Heart Disease and Stroke Statistics: A Report of US and Global Data From the American Heart Association. Circulation 153 (2026) e275–e906.

[2] V. Aboyans, M.E. Canonico, L. Chastaingt, S.S. Anand, M. Brodmann, T. Couffinhal, M.H. Criqui, E.S. Debus, L. Mazzolai, M.M. McDermott, and M.P. Bonaca, Peripheral artery disease. Nature Reviews Disease Primers 11 (2025) 68.

[3] N.F. Huang, B. Stern, B.P. Oropeza, T.S. Zaitseva, M.V. Paukshto, and J. Zoldan, Bioengineering Cell Therapy for Treatment of Peripheral Artery Disease. Arteriosclerosis, Thrombosis, and Vascular Biology 44 (2024) e66–e81.

[4] E. Tateishi-Yuyama, H. Matsubara, T. Murohara, U. Ikeda, S. Shintani, H. Masaki, K. Amano, Y. Kishimoto, K. Yoshimoto, H. Akashi, K. Shimada, T. Iwasaka, and T. Imaizumi, Therapeutic angiogenesis for patients with limb ischaemia by autologous transplantation of bone-marrow cells: a pilot study and a randomised controlled trial. The Lancet 360 (2002) 427–435.

[5] E.C. Perin, M.P. Murphy, K.L. March, R. Bolli, J. Loughran, P.C. Yang, N.J. Leeper, R.L. Dalman, J. Alexander, T.D. Henry, J.H. Traverse, C.J. Pepine, R.D. Anderson, S. Berceli, J.T. Willerson, R. Muthupillai, A. Gahremanpour, G. Raveendran, O. Velasquez, J.M. Hare, I. Hernandez Schulman, V.S. Kasi, W.R. Hiatt, B. Ambale-Venkatesh, J.A. Lima, D.A. Taylor, M. Resende, A.P. Gee, A.G. Durett, J. Bloom, S. Richman, P. G’Sell, S. Williams, F. Khan, E. Gyang Ross, M.R. Santoso, J. Goldman, D. Leach, E. Handberg, B. Cheong, N. Piece, D. DiFede, B. Bruhn-Ding, E. Caldwell, J. Bettencourt, D. Lai, L. Piller, L. Simpson, M. Cohen, S.L. Sayre, R.W. Vojvodic, L. Moyé, R.F. Ebert, R.D. Simari, and A.T. Hirsch, Evaluation of Cell Therapy on Exercise Performance and Limb Perfusion in Peripheral Artery Disease. Circulation 135 (2017) 1417–1428.

[6] Phase I/Phase II Safety and Preliminary Efficacy Study Using Low Frequency Ultrasound in Addition to Adipose Derived Stem Cells (ADSCs) in Patients With Moderate to Severe Lower Extremity Peripheral Arterial Disease (PAD). in: M. SonaCare, (Ed.), 2016.

[7] P.M. Grossman, E.R. Mohler, B.J. Roessler, R.L. Wilensky, B.L. Levine, E.Y. Woo, G.R. Upchurch, J. Schneiderman, B. Koren, M. Hutoran, D. Gershstein, and M.Y. Flugelman, Phase I study of multi-gene cell therapy in patients with peripheral artery disease. Vascular Medicine 21 (2016) 21–32.

[8] Phase 1/2, Open Label & Double Blind Randomized Placebo-controlled Study to Assess the Feasibility of BGC101 (EnEPC) in the Treatment of Peripheral Arterial Disease (PAD) With Critical Limb Ischemia (CLI). in: H. Laniado, and C. Rabin Medical, (Eds.), 2016.

[9] Phase I Study of Intramuscular (IM) Injection of Allogeneic PLX-PAD Cells for the Treatment of Critical Limb Ischemia. PLX-PAD Are Mesenchymal-like Stromal Cells Derived From a Full Term Placenta. These Placental Adherent Stromal Cells (ASCs) Are Expanded in the Company’s Proprietary PluriXTM 3D Bioreactor System. PLX Cells Are Immune Privileged and Possess Immunomodulatory Properties, 2009.

[10] J.T. Krawiec, J.S. Weinbaum, C.M. St Croix, J.A. Phillippi, S.C. Watkins, J.P. Rubin, and D.A. Vorp, A cautionary tale for autologous vascular tissue engineering: impact of human demographics on the ability of adipose-derived mesenchymal stem cells to recruit and differentiate into smooth muscle cells. Tissue Eng Part A 21 (2015) 426–37.

[11] D. Thirabanjasak, K. Tantiwongse, and P.S. Thorner, Angiomyeloproliferative lesions following autologous stem cell therapy. J Am Soc Nephrol 21 (2010) 1218–22.

[12] V.M. Ravi Mythili, R.L. Rajendran, R. Arun, V.K. Thasma Loganathbabu, D. Reyaz, A.K. Nagarajan, B.-C. Ahn, and P. Gangadaran, Emerging Strategies for Revascularization: Use of Cell-Derived Extracellular Vesicles and Artificial Nanovesicles in Critical Limb Ischemia. Bioengineering 12 (2025) 92.

[13] Y. Tamaru, Y. Yoshioka, S. Kikuchi, and T. Ochiya, Extracellular Vesicle-Mediated Angiogenesis in Peripheral Artery Disease: Context-Dependent Effects in Ischemic Limbs and Atherosclerotic Plaques. International Journal of Molecular Sciences 27 (2026) 9725.

[14] P. Mathiyalagan, Y. Liang, D. Kim, S. Misener, T. Thorne, C.E. Kamide, E. Klyachko, D.W. Losordo, R.J. Hajjar, and S. Sahoo, Angiogenic Mechanisms of Human CD34(+) Stem Cell Exosomes in the Repair of Ischemic Hindlimb. Circ Res 120 (2017) 1466–1476.

[15] P. Gangadaran, R.L. Rajendran, H.W. Lee, S. Kalimuthu, C.M. Hong, S.Y. Jeong, S.W. Lee, J. Lee, and B.C. Ahn, Extracellular vesicles from mesenchymal stem cells activates VEGF receptors and accelerates recovery of hindlimb ischemia. J Control Release 264 (2017) 112–126.

[16] K. Kmiotek-Wasylewska, A. Labedz-Maslowska, S. Bobis-Wozowicz, E. Karnas, S. Noga, M. Sekula-Stryjewska, O. Woznicka, Z. Madeja, B. Dawn, and E.K. Zuba-Surma, Induced pluripotent stem cell-derived extracellular vesicles enriched with miR-126 induce proangiogenic properties and promote repair of ischemic tissue. FASEB J 38 (2024) e23415.

[17] J. Guo, X. Yang, J. Chen, C. Wang, Y. Sun, C. Yan, S. Ren, H. Xiong, K. Xiang, M. Zhang, C. Li, G. Jiang, X. Xiang, G. Wan, T. Jiang, Y. Kang, X. Xu, Z. Chen, and W. Li, Exosomal miR-125b-5p derived from adipose-derived mesenchymal stem cells enhance diabetic hindlimb ischemia repair via targeting alkaline ceramidase 2. Journal of Nanobiotechnology 21 (2023) 189.

[18] Q. Pan, X. Xu, W. He, Y. Wang, Z. Xiang, X. Jin, Q. Tang, T. Zhao, and X. Ma, Enrichment of miR-17-5p enhances the protective effects of EPC-EXs on vascular and skeletal muscle injury in a diabetic hind limb ischemia model. Biol Res 56 (2023) 16.

[19] J. Lee, S.R. Var, D. Chen, D.E. Natera-Rodriguez, M. Hassanipour, M.D. West, W.C. Low, A.W. Grande, and D. Larocca, Exosomes derived from highly scalable and regenerative human progenitor cells promote functional improvement in a rat model of ischemic stroke. bioRxiv (2025).

[20] J. Lee, H. Sternberg, P.A. Bignone, J. Murai, N.N. Malik, M.D. West, and D. Larocca, Clonal and Scalable Endothelial Progenitor Cell Lines from Human Pluripotent Stem Cells. Biomedicines 11 (2023).

[21] S. Wang, A.B. Aurora, B.A. Johnson, X. Qi, J. McAnally, J.A. Hill, J.A. Richardson, R. Bassel-Duby, and E.N. Olson, The Endothelial-Specific MicroRNA miR-126 Governs Vascular Integrity and Angiogenesis. Developmental Cell 15 (2008) 261–271.

[22] J.E. Fish, M.M. Santoro, S.U. Morton, S. Yu, R.F. Yeh, J.D. Wythe, K.N. Ivey, B.G. Bruneau, D.Y. Stainier, and D. Srivastava, miR-126 regulates angiogenic signaling and vascular integrity. Dev Cell 15 (2008) 272–84.

[23] T.A. Harris, M. Yamakuchi, M. Ferlito, J.T. Mendell, and C.J. Lowenstein, MicroRNA-126 regulates endothelial expression of vascular cell adhesion molecule 1. Proc Natl Acad Sci U S A 105 (2008) 1516–21.

[24] A. Schober, M. Nazari-Jahantigh, Y. Wei, K. Bidzhekov, F. Gremse, J. Grommes, R.T. Megens, K. Heyll, H. Noels, M. Hristov, S. Wang, F. Kiessling, E.N. Olson, and C. Weber, MicroRNA-126-5p promotes endothelial proliferation and limits atherosclerosis by suppressing Dlk1. Nat Med 20 (2014) 368–76.

[25] H.S. Cheng, D. Pérez-Cremades, R. Zhuang, A. Jamaiyar, W. Wu, J. Chen, A. Tzani, L. Stone, J. Plutzky, T.E. Ryan, P.P. Goodney, M.A. Creager, M.S. Sabatine, M.P. Bonaca, and M.W. Feinberg, Impaired angiogenesis in diabetic critical limb ischemia is mediated by a miR-130b/INHBA signaling axis. JCI Insight 8 (2023).

[26] W. Yan, Y. Wang, Y. Chen, Y. Guo, Q. Li, and X. Wei, Exosomal miR-130b-3p Promotes Progression and Tubular Formation Through Targeting PTEN in Oral Squamous Cell Carcinoma. Front Cell Dev Biol 9 (2021) 616306.

[27] J.L. Heuslein, S.P. McDonnell, J. Song, B.H. Annex, and R.J. Price, MicroRNA-146a Regulates Perfusion Recovery in Response to Arterial Occlusion via Arteriogenesis. Front Bioeng Biotechnol 6 (2018) 1.

[28] K. Li, D. Ching, F.S. Luk, and R.L. Raffai, Apolipoprotein E enhances microRNA-146a in monocytes and macrophages to suppress nuclear factor-κB-driven inflammation and atherosclerosis. Circ Res 117 (2015) e1–e11.

[29] K.D. Taganov, M.P. Boldin, K.J. Chang, and D. Baltimore, NF-kappaB-dependent induction of microRNA miR-146, an inhibitor targeted to signaling proteins of innate immune responses. Proc Natl Acad Sci U S A 103 (2006) 12481–6.

[30] A. Zernecke, K. Bidzhekov, H. Noels, E. Shagdarsuren, L. Gan, B. Denecke, M. Hristov, T. Köppel, M.N. Jahantigh, E. Lutgens, S. Wang, E.N. Olson, A. Schober, and C. Weber, Delivery of MicroRNA-126 by Apoptotic Bodies Induces CXCL12-Dependent Vascular Protection. Science Signaling 2 (2009) ra81–ra81.

[31] H. Hu, B. Wang, C. Jiang, R. Li, and J. Zhao, Endothelial progenitor cell-derived exosomes facilitate vascular endothelial cell repair through shuttling miR-21-5p to modulate Thrombospondin-1 expression. Clinical Science 133 (2019) 1629–1644.

[32] M.C. Deregibus, V. Cantaluppi, R. Calogero, M. Lo Iacono, C. Tetta, L. Biancone, S. Bruno, B. Bussolati, and G. Camussi, Endothelial progenitor cell–derived microvesicles activate an angiogenic program in endothelial cells by a horizontal transfer of mRNA. Blood 110 (2007) 2440–2448.

[33] V. Cantaluppi, S. Gatti, D. Medica, F. Figliolini, S. Bruno, M.C. Deregibus, A. Sordi, L. Biancone, C. Tetta, and G. Camussi, Microvesicles derived from endothelial progenitor cells protect the kidney from ischemia–reperfusion injury by microRNA-dependent reprogramming of resident renal cells. Kidney International 82 (2012) 412–427.

[34] A. Ranghino, V. Cantaluppi, C. Grange, L. Vitillo, F. Fop, L. Biancone, M.C. Deregibus, C. Tetta, G.P. Segoloni, and G. Camussi, Endothelial progenitor cell-derived microvesicles improve neovascularization in a murine model of hindlimb ischemia. Int J Immunopathol Pharmacol 25 (2012) 75–85.

[35] G. Raposo, and W. Stoorvogel, Extracellular vesicles: exosomes, microvesicles, and friends. J Cell Biol 200 (2013) 373–83.

[36] T. Zhang, A.D.C. Nunes, J. Lee, D. Larocca, G. Camussi, S.K. Lim, V.U. Bascones, L. Angelini,

