## Supplemental Table 1 for "Angiogenic embryonic endothelial progenitor cell exosomes improve blood perfusion in hindlimb ischemia model"

**Table S1. All log fold change values and full analysis of miRNA.**

| **Functional module** | **miRNA** | **miRNA family** | **eEPC-exosomes batch 1** | **eEPC-exosomes batch 2** | **eEPC-exosomes batch 3** | **eEPC-exosomes mean** | **eEPC-exosomes SD** | **Fibroblast-derived exosomes (average)** | **Fold change (eEPC +**  **1) / (fibroblast + 1)** | **log2 fold change** | **Replicate 1 > 5x replicates 2 and 3** |
| --- | --- | --- | --- | --- | --- | --- | --- | --- | --- | --- | --- |
| Pro-angiogenic | miR-126-3p | miR-126 | 40.05 | 36.2 | 49.9 | 42.05 | 7.07 | 0 | 43.05 | 5.43 | No |
| Pro-angiogenic | miR-130a-3p | miR-130 | 15.17 | 34.64 | 41.28 | 30.36 | 13.57 | 8.31 | 3.37 | 1.75 | No |
| Pro-angiogenic | miR-126-5p | miR-126 | 30.22 | 22.27 | 33.54 | 28.68 | 5.79 | 0.3 | 22.83 | 4.51 | No |
| Pro-angiogenic | miR-130b-3p | miR-130 | 22.5 | 16.55 | 23.2 | 20.75 | 3.65 | 0.48 | 14.7 | 3.88 | No |
| Pro-angiogenic | miR-93-5p | miR-106b~25 (miR-17 seed) | 12.11 | 17.45 | 15 | 14.85 | 2.67 | 7.81 | 1.8 | 0.85 | No |
| miR-17~92 family | miR-20a-5p | miR-17~92 | 45.03 | 59.34 | 10.77 | 38.38 | 24.96 | 20.82 | 1.8 | 0.85 | No |
| miR-17~92 family | miR-20b-5p | miR-106a~363 | 20.35 | 43.24 | 32.14 | 31.91 | 11.45 | 2.41 | 9.65 | 3.27 | No |
| miR-17~92 family | miR-17-5p | miR-17~92 | 28.72 | 32.2 | 34.12 | 31.68 | 2.74 | 4.3 | 6.17 | 2.62 | No |
| miR-17~92 family | miR-106a-5p | miR-106a~363 | 14.94 | 34.58 | 32.87 | 27.46 | 10.88 | 1.76 | 10.31 | 3.37 | No |
| miR-17~92 family | miR-92a-3p | miR-17~92 | 10.22 | 19.06 | 19.47 | 16.25 | 5.23 | 1.08 | 8.29 | 3.05 | No |
| Angiogenic restraint | miR-16-5p | miR-15/16 | 204.48 | 174.17 | 227.2 | 201.95 | 26.61 | 48.58 | 4.09 | 2.03 | No |
| Angiogenic restraint | miR-22-3p | miR-22 | 52.49 | 32.58 | 46.6 | 43.89 | 10.23 | 20.12 | 2.13 | 1.09 | No |
| Angiogenic restraint | miR-221-3p | miR-221/222 | 42.1 | 38.7 | 43.85 | 41.55 | 2.62 | 22.05 | 1.85 | 0.88 | No |
| Angiogenic restraint | miR-320a | miR-320 | 54.91 | 26.22 | 34.91 | 38.68 | 14.71 | 12 | 3.05 | 1.61 | No |
| Angiogenic restraint | miR-320b | miR-320 | 44.35 | 21.02 | 24.77 | 30.05 | 12.53 | 11.09 | 2.57 | 1.36 | No |
| Angiogenic restraint | miR-320c | miR-320 | 20.16 | 10.36 | 15.98 | 15.5 | 4.92 | 1.61 | 6.32 | 2.66 | No |
| Angiogenic restraint | miR-24-3p | miR-23~27~24 | 30.16 | 6.72 | 1.44 | 12.77 | 15.29 | 3.52 | 3.05 | 1.61 | No |
| Angiogenic restraint | miR-191-5p | miR-191 | 22.97 | 6.54 | 2.67 | 10.73 | 10.78 | 5.18 | 1.9 | 0.92 | No |
| mTOR/IGF1R | miR-100-5p | miR-99/100 | 54.32 | 6.22 | 0.96 | 20.5 | 29.41 | 18.99 | 1.08 | 0.11 | Yes |
| mTOR/IGF1R | miR-99a-5p | miR-99/100 | 34.83 | 4.83 | 0.3 | 13.32 | 18.77 | 6.96 | 1.8 | 0.85 | Yes |
| mTOR/IGF1R | miR-99b-5p | miR-99/100 | 9.3 | 10.05 | 10 | 9.78 | 0.42 | 0.63 | 6.62 | 2.73 | No |
| Fibrosis/ECM | miR-21-5p | miR-21 | 37.16 | 26.93 | 21.69 | 28.59 | 7.87 | 15.27 | 1.82 | 0.86 | No |
| Fibrosis/ECM | miR-29a-3p | miR-29 | 65.3 | 2.44 | 0.45 | 22.73 | 36.88 | 4.48 | 4.33 | 2.11 | Yes |
| Fibrosis/ECM | miR-199a-5p | miR-199 | 37.87 | 0.15 | 0.22 | 12.75 | 21.76 | 3.97 | 2.77 | 1.47 | Yes |
| Inflammation | miR-146a-5p | miR-146 | 62.17 | 0.29 | 0.22 | 20.89 | 35.75 | 0 | 21.89 | 4.45 | Yes |
| Metabolism /adipogenesis | let-7d-5p | let-7 | 26.5 | 17.23 | 23.73 | 22.49 | 4.76 | 9.19 | 2.3 | 1.2 | No |
| Metabolism/ adipogenesis | let-7a-5p | let-7 | 27.41 | 15.32 | 24 | 22.24 | 6.23 | 6.4 | 3.14 | 1.65 | No |
| Metabolism/ adipogenesis | let-7g-5p | let-7 | 21.5 | 16.79 | 13.51 | 17.27 | 4.02 | 3.59 | 3.98 | 1.99 | No |
| Metabolism/ adipogenesis | miR-103a-3p | miR-15/107 | 19.81 | 9.69 | 12.34 | 13.95 | 5.25 | 6.29 | 2.05 | 1.04 | No |
| Metabolism/ adipogenesis | let-7b-5p | let-7 | 15.49 | 12.33 | 11.41 | 13.08 | 2.14 | 2.37 | 4.18 | 2.06 | No |
| Metabolism/ adipogenesis | let-7c-5p | let-7 | 11.62 | 12.79 | 11.04 | 11.82 | 0.89 | 1.01 | 6.38 | 2.67 | No |
| Metabolism/ adipogenesis | miR-107 | miR-15/107 | 12.55 | 7.06 | 11.36 | 10.32 | 2.89 | 4.16 | 2.19 | 1.13 | No |
| EV biomarker | miR-3610 | none | 326.51 | 261.4 | 190.64 | 259.52 | 67.95 | 412.21 | 0.63 | -0.67 | No |
